# Decoupled drivers of presence, richness, and speciation in island adaptive radiations

**DOI:** 10.64898/2026.12.04.771451

**Authors:** Kristen M. Martinet, Cristian Román-Palacios

## Abstract

Islands have served as natural laboratories for understanding the origins of biodiversity, yet the degree to which general principles govern diversification across isolated systems remains unclear. We tested whether two features of island biodiversity generalize across archipelagos and independently radiating lineages. Losos and Schluter (2000) identified a threshold island area above which *in situ* speciation accounts for the majority of species richness in Caribbean *Anolis* lizards, but whether this threshold holds across lineages and archipelagos has not been tested. We inferred species- and speciation-area relationships for Caribbean *Anolis* and *Eleutherodactylus*, Galápagos finches and *Scalesia*, and Hawaiian *Tetragnatha* and silverswords. Breakpoints in species-area relationships occurred at consistent island areas across four of the six radiations, but richness strongly increased above the breakpoint only in Caribbean lineages. Exceeding the threshold area therefore does not reliably indicate speciation-driven richness. We then fit regression models incorporating geological, environmental, and lineage-specific predictors to identify drivers of species richness and presence. Variables governing richness and presence were largely non-overlapping: island area and elevation predicted richness, while distance-based variables predicted presence. Together, these results show that species richness and presence are driven by distinct ecological filters, and that island area alone is insufficient to predict biodiversity patterns.

## Introduction

The uneven distribution of biodiversity across the globe reflects the interplay of colonization, extinction, and speciation, processes that are potentially nowhere more tractable to study than on islands. Islands and archipelagos have long served as natural laboratories for understanding the origins and maintenance of biodiversity. Their isolation, replicated geography, and constrained spatial scales make them uniquely suited for testing macroevolutionary and macroecological theory (Losos and Ricklefs 2009). Among the most interesting outcomes of island colonization is adaptive radiation, in which a colonizing lineage rapidly diversifies as it takes advantage of ecological opportunity. The most well-studied adaptive radiations have taken place on islands, including *Anolis* lizards in the Caribbean and Darwin’s finches in the Galápagos Islands. The Equilibrium Theory of Island Biogeography (MacArthur and Wilson 1967) established that island species richness reflects the dynamic balance between immigration and extinction, modulated by island area and isolation. Subsequent frameworks, particularly the General Dynamic Model (Whittaker et al. 2008), expanded this view by incorporating island ontogeny, topographic complexity, and speciation rate, recognizing that *in situ* diversification (not just colonization) is central to richness patterns on larger and older islands.

A key contribution to understanding the role of speciation in island systems came from Losos and Schluter (2000), who identified a threshold island size above which *in situ* speciation, rather than immigration, accounts for the majority of species richness in *Anolis* lizards on the Greater Antilles. The mechanistic appeal of this threshold, which explicitly links island area to evolutionary process rather than merely to pattern, has made it broadly influential. Since its publication, the threshold has been used to explain why larger islands tend to harbor greater species richness. For instance, Gao and Wang (2023) identify *in situ* speciation on sufficiently large islands as a principal structuring force for insular communities in the West Indies, while Gillespie and Whittaker (2025) assert that diversification requires islands exceeding a threshold size. Rebouças et al. (2026) similarly find island area to be the dominant predictor of evolutionary distinctiveness in island frogs, attributing this in part to *in situ* speciation on large islands. Yet, the generality of this threshold has not been rigorously tested across isolated systems. The original analysis presented by Losos and Schluter (2000) was conducted within a single lineage and a single archipelago. Thus, it remains unclear whether the threshold reflects a universal biological principle or an *Anolis*- and Greater Antilles-specific outcome. Indeed, *in situ* speciation is not universally constrained to large systems: African cichlids (Wagner et al. 2014) and several coregonid and salmonid fishes (Blain et al. 2024) diversify rapidly even in small lakes. Even among lineages sharing the same diversification mechanism (i.e., adaptive radiation) the area threshold may differ substantially or may not be the primary driver of species richness at all.

Here we test whether the *in situ* speciation threshold identified by Losos and Schluter (2000) is a general feature of island adaptive radiations or a pattern specific to *Anolis* in the Greater Antilles. We infer species- and speciation-area relationships for six independently radiating taxa distributed across three archipelagos, providing the first comparison of this threshold across independently radiating lineages in multiple archipelagos. This comparative design allows us to distinguish system-specific signatures from broadly generalizable principles. Next, we ask whether area itself generalizes as a driver, fitting models that incorporate taxon-specific, environmental, and geological variables to identify significant predictors of species richness across the same lineages. Using the same framework, we also determine whether the factors governing species presence on islands differ from those governing richness. This distinction has implications for how colonization and diversification jointly shape island community structure. Together, these analyses provide insights as to when and where *in situ* speciation is a primary engine of island biodiversity, with consequences for how biodiversity patterns across the world’s archipelagos are understood.

## Methods

We compared drivers of species richness and presence across lineages that have diversified via adaptive radiation, both within and among three archipelagos. We focused on six phylogenetically independent radiating lineages, two occurring on each archipelago: *Anolis* lizards, *Eleutherodactylus* frogs, Galápagos finches, *Scalesia* plants, *Tetragnatha* spiders (Spiny leg clade), and Hawaiian silversword plants, distributed across the Caribbean Islands, the Galápagos Islands, and Hawai i respectively. These six lineages were chosen due to the known agreement on their status as adaptive radiations (Fernandez-Mazuecos 2020; Gillespie et al. 2020; Jiménez-Ortega et al. 2022), the availability of recent time-calibrated phylogenetic trees (see Table S1), and spatial data for several of their species (GBIF 2026; IUCN 2025). Our analyses were conducted in two sequential stages. First, we characterized biodiversity patterns using species-area relationships (SARs) and speciation-area relationships (SpARs), which together describe how richness and the rate of *in situ* speciation scale with island area, and whether a threshold exists above which speciation drives richness. Second, we fit Generalized Linear Mixed Models (GLMMs) to identify the geological, environmental, and lineage-specific variables that best explain species richness and presence across islands.

### Species-Area Relationships

We inferred species-area relationships (SARs) for each of the six focal lineages using the “create_SAR” function from the *ssarp* R package (Martinet et al. 2026), which fits piecewise log-linear models to species richness as a function of log island area and selects among models with up to a user-specified number of breakpoints by AIC. We set the “npsi” parameter to one, specifying a maximum number of one breakpoint. AIC comparisons then determined whether a single-breakpoint model fits better than a no-breakpoint model. A breakpoint in the SAR is interpreted as the island area threshold above which *in situ* speciation becomes the dominant contributor to species richness, following Losos and Schluter (2000). We generated 95% confidence intervals around breakpoints using the “confint” function from the *stats* R package (R Core Team 2026).

### Speciation-Area Relationships

Speciation-area relationships (SpARs) characterize how per-island speciation rate scales with island area. These relationships provide a mechanistic context for patterns in the SARs and allow us to test whether SAR breakpoints correspond to transitions in the dominant macroevolutionary processes. Per-island speciation rates were estimated using the “bd.ms” function from the *geiger* R package (Pennell et al. 2014), which employs diversification rate estimation equations from Magallón and Sanderson (2001), for each monophyletic subtree composed entirely of species present on a given island. While Magallón and Sanderson (2001) discuss estimating diversification rates (i.e., speciation rate subtracted by extinction rate), we focus on results from the “bd.ms” function run with an extinction fraction of 0, and refer to these results as speciation rates. We also report results for extinction fraction values of 0.5 and 0.9 in the Supplemental Information (Figures S3-S4). Alternative extinction fractions yield consistent results, with changes being exclusively related to the magnitude of rates and not to the overall structure of the SpARs. When multiple subtrees included the same species (i.e., when smaller subtrees were subsets of larger ones), only the largest subtree was used to estimate a speciation rate. Where multiple subtrees were present on a single island, rates were averaged arithmetically across subtrees.

We used published time-calibrated phylogenetic trees for each lineage, and with the exception of Galápagos finches, only one tree was available from each source (Table S1; Fernandez-Mazuecos et al. 2020; Jetz et al. 2012; Kennedy et al. 2022; Landis et al. 2018; Patton et al. 2021; Portik et al. 2023). When tree files were not available from a given publication in nexus or newick formats (true for *Scalesia*, *Tetragnatha*, and Hawaiian silverswords), we used TreeSnatcher Plus to extract the phylogeny (Laubach and von Haeseler 2007). A “multiphylo” object was obtained from Jetz et al. (2012) with the Ericson et al. (2006) backbone in order to infer the SpAR for Galápagos finches, but a consensus tree was uninformative due to resulting polytomies indicative of the importance of hybridization in Galápagos finch species richness (Farrington et al. 2014; Zink and Vázquez-Miranda 2019). Therefore, we inferred SpARs for every tree and plotted them on top of each other with a transparent color to determine whether there was a dominant pattern that could be represented by one tree, but no dominant pattern emerged (Figure S1). Due to the stochasticity in the preliminary SpAR results ad for consistency with results presented across other lineages, a single random tree was chosen from the “multiphylo” object for use with the “bd.ms” function.

### Power Analysis

Failure to detect a breakpoint in SARs or SpARs could mean that no threshold exists, or that our data lack the resolution to find one. To separate these possibilities, we ran a simulation for each archipelago and lineage. We took the breakpoint, slopes, intercept, and residual standard deviation from the fitted Caribbean SARs and SpARs (taking the mean across *Anolis* and *Eleutherodactylus*). Then, we used the log island areas for all islands part of each archipelago or occupied by each lineage to generate 5,000 datasets in which a threshold was known to be present. For each simulated dataset, we fit a two-slope model across a grid of 50 candidate breakpoints and compared its AIC to that of a straight line, adding a penalty of two to account for the breakpoint being an estimated parameter. We counted a breakpoint as detected when the two-slope model improved AIC by more than two units. The proportion of simulations in which a breakpoint model was preferred over a linear model was used as an estimate of the statistical power of each archipelago and lineage to detect a threshold of the size we found in the Caribbean.

### Richness and Habitat Heterogeneity

Per-island species richness was estimated for each focal lineage using a range of available resources. For *Anolis* lizards, *Eleutherodactylus* frogs, and Silversword plants, per-island species richness was estimated from curated GBIF occurrence data (GBIF 2026), filtered to exclude records lacking georeferenced coordinates and records with known geospatial issues. For Galápagos finches, we used the island-level presence-absence matrix from Sanderson (2000) accessed through the *cooccur* R package to estimate the total number of co-occurring species (Griffith et al. 2016). For *Scalesia*, we generated a presence-absence matrix from Fernández-Mazuecos et al. (2020), and for *Tetragnatha* (Spiny Leg clade), from Kennedy et al. (2022). Note that while our *Tetragnatha* analyses are restricted to the Spiny Leg clade native to Hawai i, we use “*Tetragnatha*” throughout for brevity.

Habitat heterogeneity for each lineage-island combination was quantified as the number of unique habitat types from the global terrestrial habitat map of Jung et al. (2020; level 2 classification), cropped to each taxon’s range as defined by IUCN or, when IUCN data was insufficient, by a 10m buffer around GBIF occurrence records (Text S1; Table S2; GBIF 2026; IUCN 2025). We selected the level 2 classification from Jung et al. (2020) because the habitat types are more specific and granular compared to level 1.

### Geological and Environmental Variables

We compiled island-level data on topography, geographic isolation, and climatic stability. Island boundaries were obtained from shapefiles for the Caribbean Islands (Sayre 2023), the Galápagos Islands (Mazon 2025), and Hawai i (Hawai i Statewide GIS Program 2024). Digital Elevation Models (DEMs) for each archipelago were accessed using the “get_elev_raster” function from the *elevatr* R package (Hollister 2025). Island-level polygons were passed as locations to the function and zoom level (z parameter) was set to 10. These DEMs were used to extract mean, median, minimum, and maximum elevation for each island. Topographic complexity was quantified using the Terrain Ruggedness Index (TRI), which measures the mean absolute difference in elevation between each cell and its neighbors, ultimately capturing local relief independent of island size. TRI was calculated using the “tri” function from the *spatialEco* R package under default parameters (Evans and Murphy 2023). Within-archipelago isolation was measured as the shortest distance (calculated using the “distance” function from the *terra* R package; Hijmans 2025) from a given island centroid to the centroid of its nearest neighbor within the same archipelago (WGS84 projection), reflecting within-system connectivity. We also measured oceanic isolation from source pools by determining the distance to the nearest continent for each island using the “st_distance” function from the *sf* R package to return distances between polygons instead of centroids (Pebesma and Bivand 2023). Continental polygons were accessed using the *rnaturalearth* R package (Massicotte and South 2026). For each lineage/archipelago pair, we also determined the nearest distance from each island on which the lineage is present to another island on which the lineage is present. If a given lineage is not present on a given island, we determined the nearest distance to an island on which the lineage is present. Finally, we extracted the Climate Stability Index (CSI) for each island based on paleoclimatic reconstructions from Herrando-Moraira et al (2022) at ∼5 km resolution.

### Analyses

For each lineage, we fit models based on islands falling within the area range bounded by the smallest island with at least one recorded species and the largest island in that archipelago.

The complete analytical dataset comprised one observation per lineage-island pair and included the following predictors: TRI, mean elevation, minimum elevation, maximum elevation, median elevation, smallest distance to another island, smallest distance to an island with an occurrence, island area, mean CSI, standard deviation of CSI, and number of unique habitats. Response variables were species richness (umber of species) and presence (1 if the lineage occurred on the island, 0 if not). We fit GLMMs with a negative binomial error distribution for species richness and a binomial error distribution for presence, with archipelago included as a random effect in all models to account for the non-independence of islands within the same archipelago. GLMMs were fit using either the “glmer” or “glmer.nb” function from the *lme4* R package depending on the necessary error distribution (Bates et al. 2015). Initially, we used a Poisson error distribution for models with species richness as the response variable, but overdispersion was detected using the “check_overdispersion” function from the *performance* R package (Lüdecke et al. 2021). By using a negative binomial error distribution, we avoid this previously detected overdispersion. Given that there are only three levels for the random effect in these models (archipelago), we ran equivalent models with archipelago as a covariate instead of a random effect to determine whether results would be impacted by the treatment of archipelago. All predictor variables were standardized to zero mean and unit variance prior to model fitting using the “scale” function in base R (R Core Team 2026).

We acknowledge that measuring the nearest distance to another island on which the lineage is present relies on one of the response variables in our models (presence) which may result in some circularity for the analyses in which presence is the response variable. While this predictor and response are not completely independent of each other, we use the distance from a given island to the nearest island on which the lineage is present to describe the spatial context of the distribution of taxa, and do not interpret it as an explicit predictor of colonization. Yet, we also present an alternative analysis in the supplement that excludes the nearest distance to another island on which the lineage is present from models with presence as the response variable (Table S3). We detected congruence in results that included and excluded presence-based distance metrics for models with presence as the response variable. Given that these supplementary results are consistent, our main results include the nearest distance to another island on which the lineage is present as a predictor in models with presence as the response variable to preserve consistency with the richness-based models.

Pairwise correlations among predictors were assessed using Pearson’s r; where |r| > 0.7, we retained the variable with the stronger a priori ecological justification and removed the other to avoid collinearity (Dormann et al. 2013). For example, among the four elevation metrics, we retained maximum elevation because summit altitude has well-documented effects on montane species richness (Moradi et al. 2020). A correlogram of all pairwise correlations is provided in Figure S2. After removing correlated variables, the final list of predictors included distance to mainland, distance to nearest island, distance to nearest island with taxon presence, island area, maximum elevation, mean CSI, standard deviation of CSI, TRI, and number of habitats. The standard error around the mean of island-level variables that do not have different values depending on taxon are presented in Figure 1. Summary statistics describing the final list of predictor variables are presented in Table S4.

**Figure 1.**
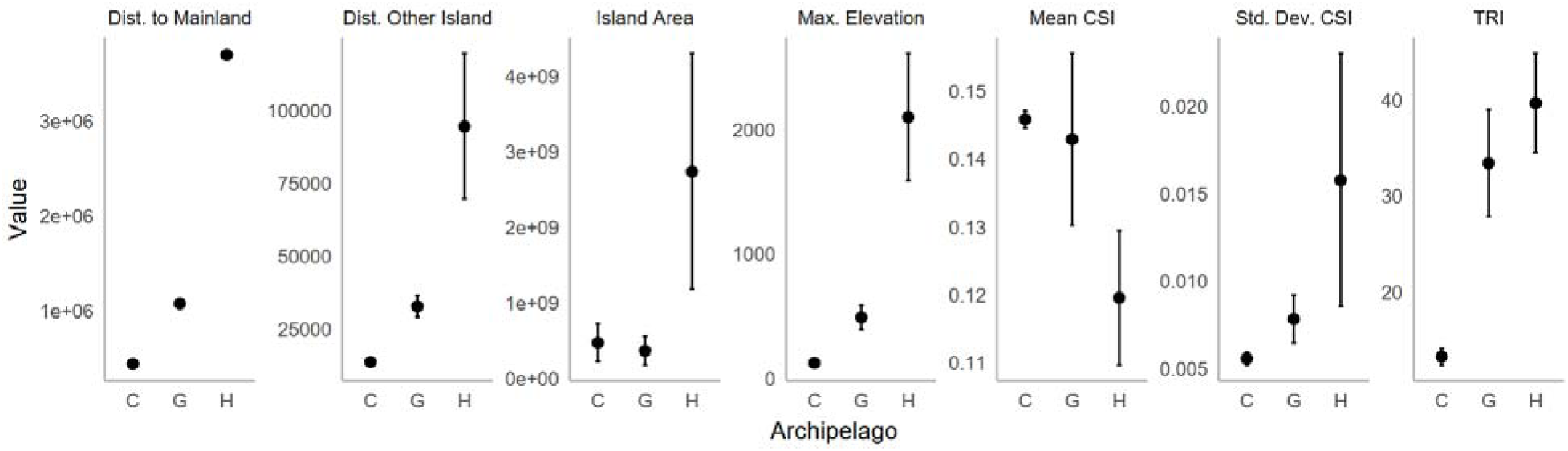
Standard error around the mean of island-level variables used in the generalized linear mixed models described here. Archipelago names are represented with their first letter: C (Caribbean), G (Galápagos), and H (Hawai i). Acronym definitions: TRI = Terrain Ruggedness Index, CSI = Climate Stability Index.

We used an information-theoretic model selection approach in which GLMMs were fit for all possible combinations of the retained predictor variables. A model selection table summarizing AIC scores for all candidate models was constructed using the “model.sel” function from the MuMIn R package (Bartoń 2025). We used a set of models with ΔAIC < 4 (confidence set), a threshold chosen to be less conservative than the conventional cutoff of 2 and to capture a broader range of parameter uncertainty across a diverse set of systems. Model-averaged coefficients were calculated across the confidence set using subset averaging, in which predictors absent from a given model receive a coefficient of zero, using the “model.avg” function from the MuMIn R package. The relative importance of each predictor was assessed using the sum of AIC weights across models in the confidence set, calculated with the “sw” function; variables with higher summed weights appeared more consistently in well-supported models and were interpreted as more important predictors of richness or presence.

## Results

We inferred species-area relationships (SARs) and speciation-area relationships (SpARs) for six lineages distributed across three archipelagos (Caribbean *Anolis* and *Eleutherodactylus*; Galápagos finches and *Scalesia*; and Hawaiian *Tetragnatha* and Silverswords) to characterize how species richness and *in situ* speciation rate scale with island area (Figure 2). We then fit generalized linear mixed models (GLMMs) incorporating geological, environmental, and lineage-specific predictors to identify the variables that best explain species richness and presence across systems.

**Figure 2.**
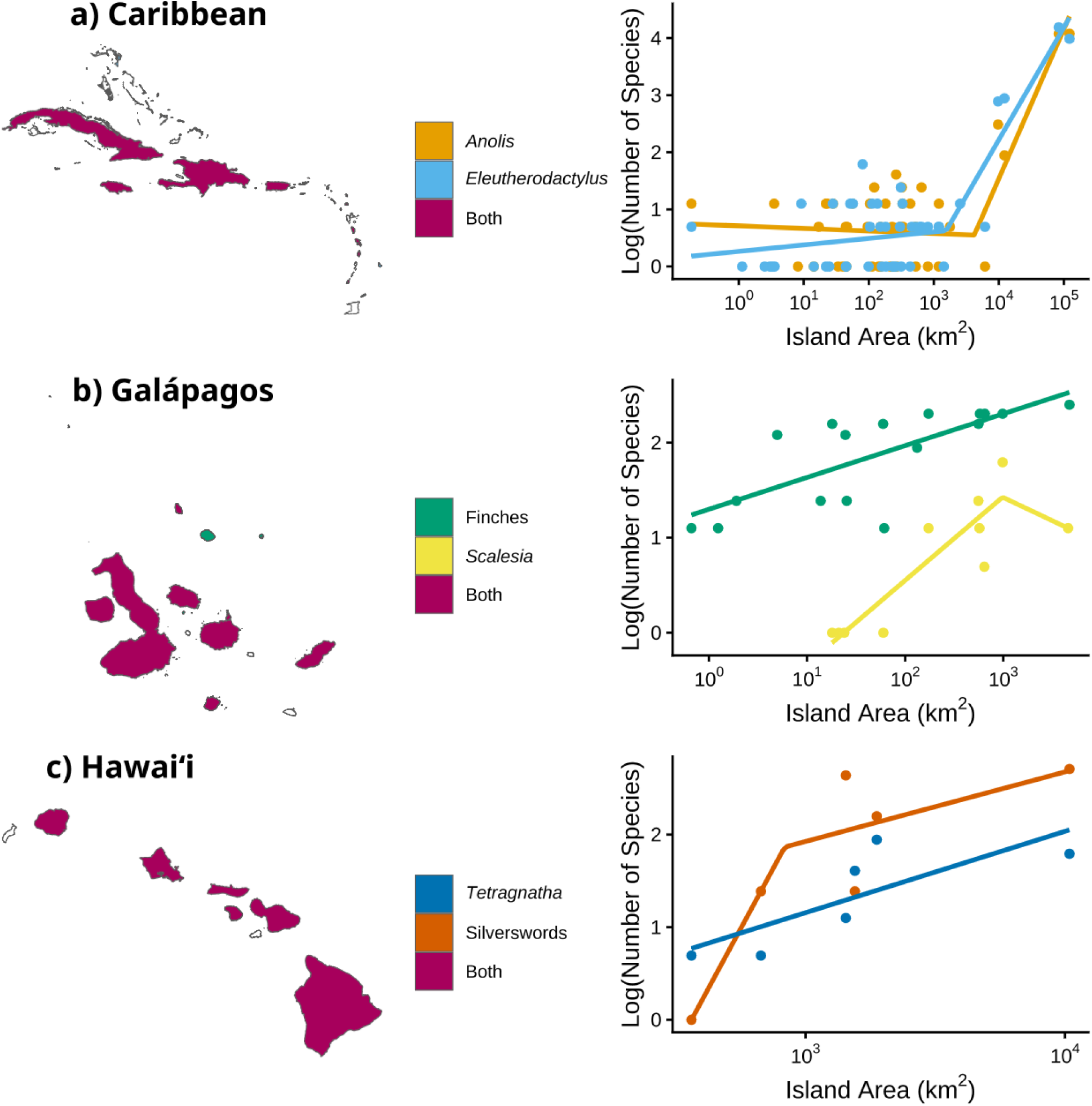
The focal archipelagos, the presence of taxa on islands, and their corresponding species-area relationships (SARs). Rows correspond to the Caribbean (a), Galápagos (b), and Hawaiian (c) Islands. The first column in each row is a map of the archipelago with color indicating the islands on which the focal taxa occur. The second column in each row displays the SARs for the pair of focal taxa on a given archipelago. The number of species and islands represented here are outlined in Table 1.

**Table 1.** Estimated breakpoints and their 95% confidence intervals (CIs) for species-area relationships of two focal lineages that have diversified through adaptive radiation on each archipelago of interest. The number of sampled species, total number of species native to each archipelago, and the number of islands sampled are also included for each lineage. The total number of species native to each archipelago for each lineage was confirmed via Velasco et al. (2018) for *Anolis*, Hedges and Díaz (2011) for *Eleutherodactylus*, Abzhanov (2010) for Galápagos finches, Cerca et al. (2025) for *Scalesia*, Kennedy et al. (2022) for *Tetragnatha*, and Landis et al. (2018) for silverswords.

| Archipelago | Taxon<br>(n sampled species/ n total species; n sampled islands) | Breakpoint<br>(log(m<sup>2</sup>)) | Lower Bound of CI (2.5%) | Upper Bound of CI (97.5%) |
|---|---|---|---|---|
| Caribbean | *Anolis*<br>(161/166; 46) | 22.2 (4192 km<sup>2</sup>) | 21.3 (1812 km<sup>2</sup>) | 23 (9696 km<sup>2</sup>) |
|  | *Eleutherodactylus*<br>(158/188; 46) | 21.2 (1587 km<sup>2</sup>) | 19.7 (368 km<sup>2</sup>) | 22.6 (6836 km<sup>2</sup>) |
| Galápagos | Finches<br>(13/15; 17) | - | - | - |
|  | *Scalesia*<br>(15/15; 10) | 20.7 (986 km<sup>2</sup>) | 19.0 (174 km<sup>2</sup>) | 22.4 (5576 km<sup>2</sup>) |
| Hawai□i | *Tetragnatha* (Spiny leg clade)<br>(19/19; 6) | - | - | - |
|  | Silverswords<br>(35/35; 6) | 21.4 (1967 km<sup>2</sup>) | 18.2 (80 km<sup>2</sup>) | 22.9 (8817 km<sup>2</sup>) |

### Trends in SARs and SpARs

SAR breakpoints were detected for four of the six focal lineages: Caribbean *Anolis* and *Eleutherodactylus*, Galápagos *Scalesia*, and Hawaiian silverswords, possibly reflecting similar diversification dynamics within these lineages. Among lineages for which breakpoints were estimated, values ranged from 986 to 4192 km^2^ and 95% confidence intervals overlapped across taxa (Table 1), but the slopes after these breakpoints were not all in the same direction (Figure 2). Confidence intervals appear wide due to converting log-transformed values to a more easily interpretable scale (i.e., log(m^2^) to km^2^), and point estimates for the breakpoints cluster tightly despite the fact that the focal lineages are independent radiations (Table 1).

The absence of a breakpoint in Galápagos finches and Hawaiian *Tetragnatha* is not attributable to the distribution of island areas in these archipelagos, since the range of island areas in each overlaps with the location of the breakpoints recovered elsewhere (Figure S3). It does, however, reflect the number of islands available. Our power analysis shows that only the Caribbean has enough islands to test for a threshold reliably. In this archipelago, which comprises 458 islands, a breakpoint of the size we estimated for *Anolis* and *Eleutherodactylus* would be recovered in every simulation. In contrast, the Galápagos would have recovered this breakpoint in 24% of simulations and Hawai i in 35% (Table S5). The failure to detect breakpoints in finches and *Tetragnatha* therefore reflects limited sampling rather than evidence that no threshold exists in these lineages.

To determine whether the breakpoints in the SARs correspond with increases in speciation rate, we inferred SpARs for each of the six focal lineages. Only Caribbean *Anolis* and *Eleutherodactylus* have breakpoints after which the speciation rate increases (Figure 3). As with the SARs, the SpARs for *Anolis* and *Eleutherodactylus* have overlapping 95% confidence intervals (Table S6). The 95% confidence intervals for the SAR breakpoints overlap with those for the SpAR breakpoints, and the point estimate is almost identical for both lineages (Table 1, Table S6). Power to detect SpAR breakpoints was low outside the Caribbean (Table S5), so we cannot rule out threshold effects in speciation rate in the Galápagos and Hawaiian lineages.

**Figure 3.**
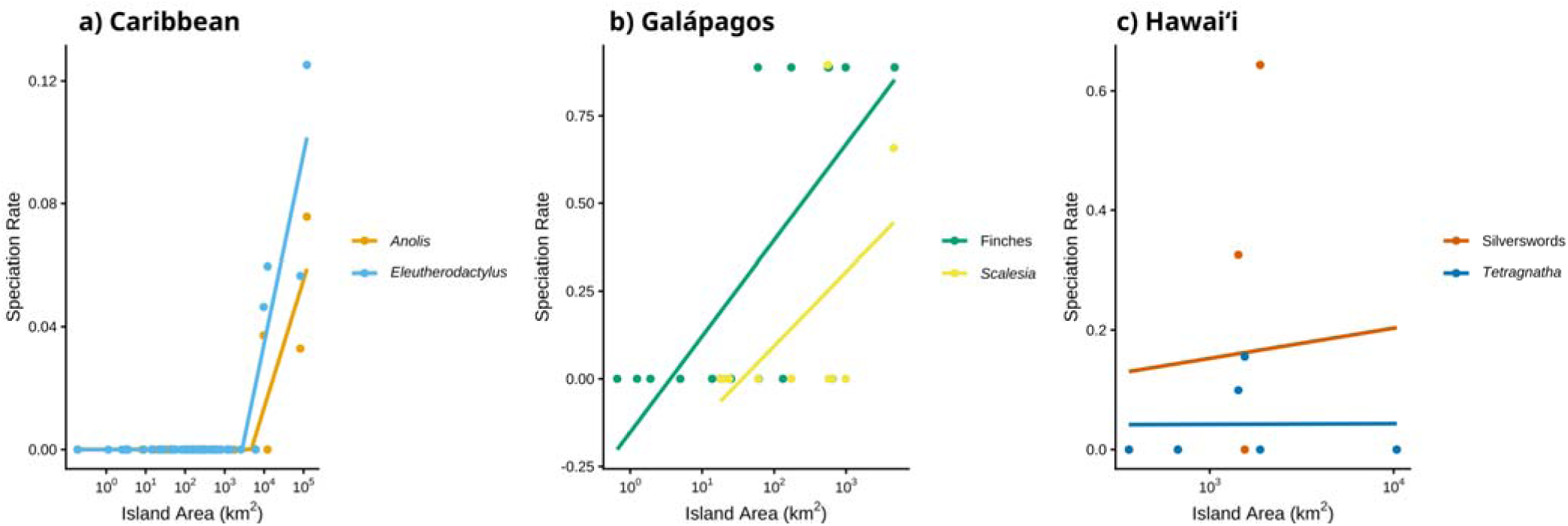
Speciation-area relationships (SpARs) for the six focal taxa, grouped by archipelago: Caribbean (a), Galápagos (b), and Hawaiian (c) Islands. Diversification rates presented on the y-axis are calculated with an extinction fraction (ε) of 0. Alternative SpARs inferred using diversification rates calculated with an extinction fraction of 0.5 and 0.9, which follow the same patterns as those presented here, are shown in Figures S4 and S5.

### Drivers of Species Richness and Presence

Differences in richness across islands are explained primarily by island area, while presence is driven by isolation-related variables. When species richness was the response, four predictors had model-averaged coefficients with 95% confidence intervals excluding zero: island area (0.120), distance to the nearest island with an occurrence (0.225), maximum elevation (0.083), and number of habitats (0.041; Figure 4, Table 2). When presence was the response, the significant predictors were distance to the nearest island with an occurrence (-0.868), distance to the nearest mainland (0.997), distance to the nearest island (0.573), and number of habitats (0.279; Figure 4, Table 2; Tables S7-S8). Island area appeared in every top richness model (importance = 1) but in fewer than a third of the presence models (importance = 0.30), while distance to the mainland and distance to the nearest island showed the reverse (distance to mainland importance = 1 for presence, 0.19 for richness; distance to nearest island importance = 1 for presence, 0.35 for richness). Distance to the nearest island with an occurrence was the only predictor significant for both responses, and its effect reversed direction: islands closer to an occupied island were more likely to hold a lineage, while islands further from one held more species. Number of habitats was the only predictor acting in the same direction on both.

**Figure 4.**
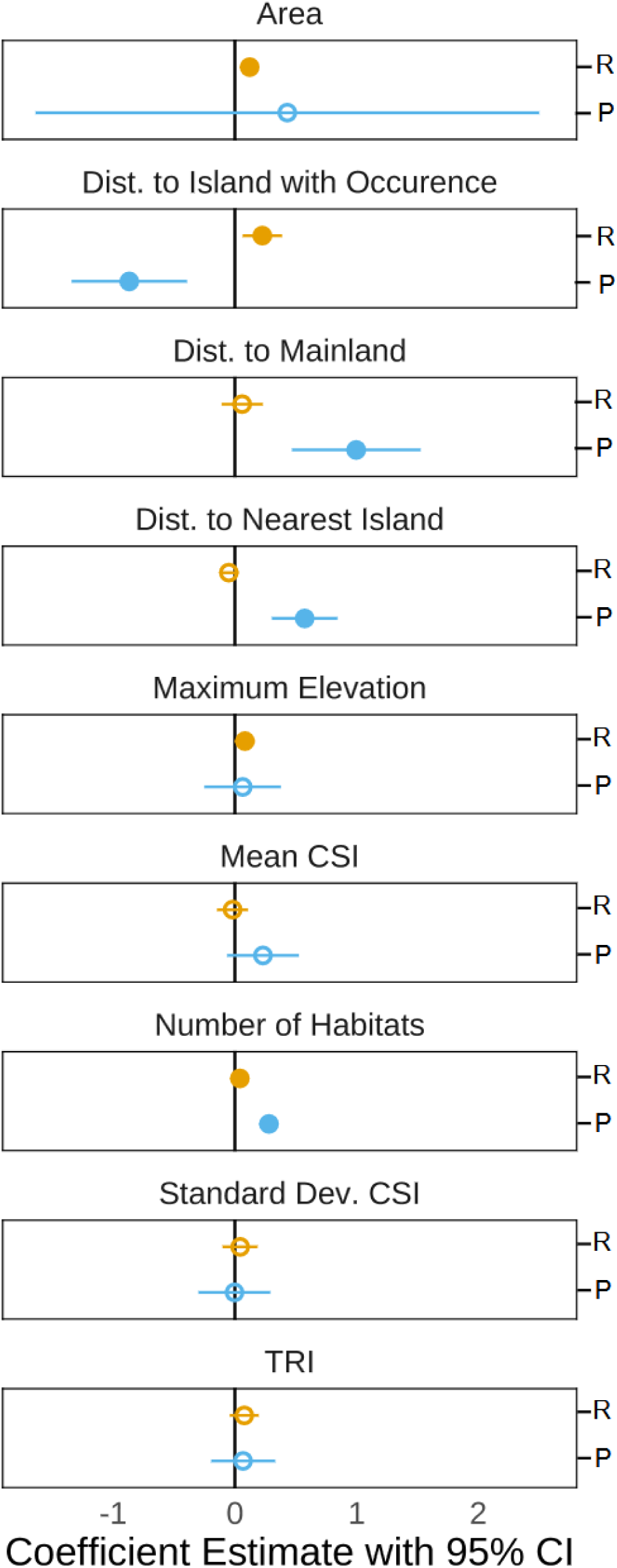
Model-averaged coefficients and their 95% confidence intervals for models with ΔAIC < 4 when either richness (R) or presence (P) is the response variable. Filled in points correspond with variables that significantly contribute to the model.

**Table 2.** Variable importance calculated using the sum of model weights for models with ΔAIC < 4. Variables with an importance of 1 appear in all models with ΔAIC < 4. Variables showing no overlap with 0 in their 95% CI coefficient estimates based on model average estimates aremarked with an asterisk (Figure 4). We show alternative analyses based on treating archipelago as covariate instead of a random effect in Table S9.

|  | Importance |  | Coefficient Point Estimate |  |
| Variable | Richness | Presence | Richness | Presence |
|---|---|---|---|---|
| Island Area | 1* | 0.30 | 0.120 | 0.431 |
| Distance to Island with Occurrence | 0.98* | 1* | 0.225 | -0.868 |
| Number of Habitats | 1* | 1* | 0.041 | 0.279 |
| Terrain Ruggedness Index | 0.41 | 0.22 | 0.076 | 0.068 |
| Distance to Mainland | 0.19 | 1* | 0.060 | 0.997 |
| Maximum Elevation | 0.76* | 0.22 | 0.083 | 0.063 |
| Distance to Nearest Island | 0.35 | 1* | -0.049 | 0.573 |
| Standard Deviation of Climate Stability Index | 0.21 | 0.20 | 0.042 | -0.004 |
| Mean of Climate Stability Index | 0.11 | 0.59 | -0.020 | 0.231 |

Maximum elevation appeared in many of the top richness models (0.76), but very few of the top presence models (0.22). TRI contributed little to either model (importance 0.22 to 0.41), and neither climate stability variable was informative.

## Discussion

We explored whether two aspects of island biodiversity generalize across archipelagos and lineages. First, breakpoints in species-area relationships appeared at a consistent island area across four of six independently radiating lineages, spanning lizards, frogs, and two plant clades in three archipelagos, but the rate of richness accumulation increased above that threshold only in the Caribbean lineages. Second, the drivers of species presence and species richness were largely distinct, with presence explained primarily by isolation-related variables and richness by island area. We discuss each of these results below, along with their implications for island biogeography, macroecology, and macroevolution.

### The Onset of Speciation-Driven Richness

Our results indicate that crossing the island area threshold identified by Losos and Schluter (2000) does not reliably mark the onset of speciation-driven richness. We recovered a threshold in both Caribbean lineages, *Anolis* and *Eleutherodactylus*, in their SARs and their SpARs, with overlapping confidence intervals around the breakpoint estimates (Table 1; Figures 2 and 3; Table S6). This result is consistent with a shared island size requirement for speciation-dominated richness in the Greater Antilles (Losos and Schluter 2000). Breakpoints also appeared in the SARs of *Scalesia* and Silverswords at island areas comparable to the Caribbean estimates, but not in their SpARs. Galápagos finches and Hawaiian *Tetragnatha* showed no breakpoint in either relationship.

These non-detections of SAR breakpoints are difficult to interpret. Only the *Anolis* and *Eleutherodactylus* datasets had adequate power to detect a threshold of the size we estimated (power = 1), and power for the remaining five lineages ranged from 0.205 to 0.411 (Table S5). Archipelago-level power was similarly low outside the Caribbean (Table S5). We therefore treat breakpoint detections as informative and non-detections as inconclusive. The absence of a threshold in Galápagos finches and *Scalesia*, and Hawaiian *Tetragnatha* and Silversword SpARs may reflect the small number of islands available in these systems rather than the absence of an area-mediated transition in speciation rate. That four of six lineages nonetheless yielded SAR breakpoints suggests that the thresholds we recover are more pronounced than the average effect we simulated.

Whether a breakpoint marks the onset of *in situ* speciation also depends on whether the second slope of the SAR and SpAR is positive and steeper. For *Scalesia*, the second slope of the fitted SAR was negative, while for silverswords, the second slope of the fitted SAR was much shallower compared to the first slope. Three explanations are possible. First, the negative and shallow slopes could be a statistical artifact. We consider this unlikely. A fitted slope is an estimated parameter rather than a failure to detect, so the low power of these datasets limits what we can conclude from absent breakpoints but not from the slopes we estimated. Simulations in which the data followed the Caribbean structure, with a breakpoint at the mean of the *Anolis* and *Eleutherodactylus* estimates and a positive second slope, recovered a positive second slope in only 20.5 to 41.1% of cases (Table S10).

Second, the negative and shallow second slopes may reflect differences in island ontogeny. Island area and age are negatively correlated in both archipelagos, weakly in the Galápagos (r =-0.24) and moderately in Hawai i (r =-0.55), so the largest islands are among the youngest. Isabela, the largest island in the Galápagos, emerged at most 0.8 Ma (Geist et al. 2014), and Hawai i Island emerged fewer than 0.75 Ma (Neall and Trewick 2008). The Caribbean shows no such pattern. Cuba is both the largest island and among the oldest, with the Greater Antilles having begun to form in the Middle Eocene (about 40 Ma) through tectonic plate reorganization (Iturralde-Vinent and MacPhee 1999; Iturralde-Vinent et al. 2016). Under the General Dynamic Model, richness rises and then falls with ontogenetic stage (Whittaker et al. 2008), so in hotspot chains the largest islands have had the least time to accumulate species. Area and age are negatively related in the Galápagos and Hawai i, which is likely an explanation for why the rate of richness accumulation declines above the threshold in these two archipelagos.

Third, a decline in richness on the largest islands could reflect ecological or anthropogenic processes (e.g., human-mediated extinctions) rather than geological ones. Competitive exclusion and niche saturation may limit richness once a lineage fills the available niche space, and recent extinction may be concentrated on the largest and most human-disturbed islands. Distinguishing among these explanations will require paleontological records and time-calibrated diversification analyses beyond the scope of this study.

Taken together, these results show that the island area at which a breakpoint appears is consistent across four independently radiating lineages spanning lizards, frogs, and two plant clades, but that what happens above that threshold is not. The rate of richness accumulation increases above the breakpoint in the Caribbean and declines in the Galápagos and Hawai i. The threshold identified by Losos and Schluter (2000) locates where the relationship between area and richness changes, but crossing it does not by itself indicate that *in situ* speciation drives richness. Whether *in situ* speciation drives richness appears to depend on the geological history of the archipelago and on the ecology of the lineage.

### Island Area Predicts Species Richness but Not Presence

Our GLMM results reveal that the variables driving species richness and those driving species presence are largely non-overlapping, pointing to distinct ecological filters operating at the establishment and diversification stages of island community assembly. Island area was a strong predictor of species richness but was unimportant for predicting presence, consistent with the core logic of Losos and Schluter (2000): area alone does not determine whether a lineage reaches an island, but once established, larger islands provide the geographic extent and environmental heterogeneity necessary for *in situ* speciation. Maximum elevation was also a significant predictor in richness models, which further supports increased environmental heterogeneity as increased elevation results in varied climatic zones and diverse habitats across islands (Weigelt et al. 2013).

Dispersal-related variables dominated the presence models, and their signs point in opposite directions depending on the subject of the distance. Distance to the nearest occupied island was negatively associated with presence, consistent with a stepping-stone model of archipelago colonization in which proximity to an established population facilitates subsequent arrival (MacArthur and Wilson 1967). Distance to the nearest mainland and distance to the nearest island were both positively associated with presence, meaning that more isolated islands were more likely to hold a lineage that underwent adaptive radiation. These results are compatible. Specifically, proximity to a source population supplies propagules, while isolation from land in general reduces the competitors and predators that would otherwise limit establishment and constrain subsequent diversification (Stroud and Losos 2016).

Distance to the nearest occupied island was the only distance variable significant for both responses, but its effect reversed between them. Islands closer to an occupied island were more likely to hold a lineage, while islands further from one held more species. This suggests that connectivity aids arrival, whereas isolation from conspecific populations promotes divergence once a lineage is established, by reducing gene flow and competition from close relatives. The reversal mirrors a fundamental duality in island biogeographic theory and provides quantitative support for the idea that the processes structuring where lineages occur are mechanistically distinct from those structuring how many species they produce.

Number of habitats was the only variable significant in the same direction for both responses, with more diverse habitat structure positively predicting presence and richness. For presence, habitat diversity likely lowers the barrier to establishment by offering a broader range of suitable conditions for colonizing propagules. For richness, it reflects the ecological opportunity argument central to adaptive radiation theory. In particular, lineages diversify more extensively when habitat heterogeneity provides distinct niche axes to partition (Losos 2010). That habitat diversity matters at both stages of community assembly points to its key role in shaping island biodiversity across taxonomically and geographically diverse systems.

We interpret richness as an outcome of *in situ* diversification, but while our models only incorporate species considered native to each island, we do not explicitly separate species produced on an island from those that arrived independently. Future work incorporating phylogenetic structure would allow for direct inferences about the interplay between colonization and speciation in island systems (see Weigelt et al. 2015). Similarly, presence records reflect colonization, extinction, and sampling effort combined. The contrast between the two sets of predictors is therefore a pattern in our data rather than a direct measurement of the underlying processes.

### Limitations

Several limitations of our analyses warrant acknowledgment. Diversification rate estimates calculated using methodology from Magallón and Sanderson (2001) are sensitive to the assumed extinction fraction and to phylogenetic sampling of island lineages, and uncertainty in these estimates propagates into the SpARs. Our richness data for some lineages rely on occurrence records that may reflect sampling intensity as much as true species distributions, particularly for plant lineages on less-visited islands.

The six focal lineages differ in dispersal ability, generation time, and niche breadth. These differences are not captured by our models. For instance, spiders and wind-dispersed plants reach islands by different means and at different rates than lizards and frogs, so the same distance variable does not represent the same barrier across lineages. We treat this heterogeneity as a strength for testing generality, since a pattern recovered across such different organisms is unlikely to be taxon-specific. However, we acknowledge that this variance limits the extent to which the coefficients from any single model can be interpreted as a shared mechanism.

Our interpretation of the negative second slopes in *Scalesia* and silverswords depends on a contrast in island ontogeny between hotspot chains and the Caribbean. However, we acknowledge that that contrast is asymmetric in how well it is resolved. Emergence ages for the Galápagos and Hawaiian Islands are constrained by radiometric dating of a simple age-progressive sequence (Geist et al. 2014; Neall and Trewick 2008). However, the geological history of the Greater Antilles involves tectonic reorganization, subsidence, and possible land bridges, and island ages there are less precisely dated and more contested (Iturralde-Vinent and MacPhee 1999; Iturralde-Vinent et al. 2016). Assigning a single emergence age to Cuba or Hispaniola is therefore less meaningful than for Isabela or Hawai i Island, which limits a formal test of ontogeny as a driver across all three archipelagos.

Finally, our power analyses show that only the *Anolis* and *Eleutherodactylus* datasets could reliably detect a threshold of the size we estimated. Resolving whether the non-detections in the other lineages reflect biology or sample size will require island systems with more islands spanning the relevant area range, rather than better phylogenies or richness data for the systems studied here.

### Conclusions

We tested whether two features of island biodiversity generalize across archipelagos and independently radiating lineages. Breakpoints in species-area relationships appeared at a consistent island area across four of six lineages spanning lizards, frogs, and two plant clades.

However, what happened after the threshold did not generalize. Specifically, richness increased above the breakpoint in the Caribbean and decreased in the Galápagos and Hawai i, where the largest islands are also the youngest. The threshold identified by Losos and Schluter (2000) locates where the relationship between area and richness changes, but crossing it does not by itself indicate that *in situ* speciation drives richness. Our second result indicated that across all six lineages, the variables predicting where a lineage occurs were largely distinct from those predicting how many species it holds. Island area predicted richness but not presence, distance-based variables predicted presence, and distance to the nearest occupied island reversed sign between the two responses. This decoupling held across organisms differing in dispersal ability, generation time, and niche breadth, which suggests it reflects a general property of island community assembly rather than the biology of any one group.

## Acknowledgements

We thank members of the Data Diversity Lab at the University of Arizona for their input on every stage of this project.

## Data Availability Statement

Data and scripts are openly available on GitHub (https://github.com/datadiversitylab/AdaptiveRadiationComp/). Curated GBIF occurrence records are available via a GBIF Derived Dataset (https://doi.org/10.15468/dd.j9cpqc).

