## Supplemental Information for "Decoupled drivers of presence, richness, and speciation in island adaptive radiations"

**In this document**

Test S1

Figures S1–S5

Tables S1–S10

**Text S1.** Estimating Species Ranges

In order to determine the habitat heterogeneity for each lineage on each archipelago of interest, we gathered range data corresponding to island-dwelling species within *Anolis*, *Eleutherodactylus*, Galápagos finches, *Scalesia*, Hawaiian silverswords, and *Tetragnatha*. These ranges were used to quantify the number of unique habitat types from the global terrestrial habitat map (level 2) from Jung et al. (2020) cropped to the combined range of all species in that lineage. This process resulted in a genus-level estimate of habitat diversity for each island in our dataset. To gather range data, we first queried IUCN’s database to determine how many species ranges were available for each lineage. If there was a small number of available ranges for a particular lineage (e.g., 4 observations for Galápagos finches; Table S1), we compared the total number of habitats on an island to the estimated number of habitats occupied by the lineage. If the estimated number of habitats occupied by the lineage was close to the total number of habitats on each island (i.e., within 5%), we concluded that even while few species were contributing to the estimated number of habitats, the resulting value was still representative of the number of habitats truly occupied by the lineage. If there was a small number of available ranges for a particular lineage that did not result in an estimated number of habitats that was comparable to the total number of habitats on an island, we added a 10 m buffer around occurrence records from GBIF to estimate species ranges used in the main results. To assess the sensitivity of this methodology, we also employed buffers informed by the dispersal ability of the lineages. For Galápagos *Scalesia*, we employed a 10 km buffer due to its limited dispersal ability (Fernandez-Mazuecos et al. 2020), and for Hawaiian *Tetragnatha*, we employed a 50 km buffer due to its high dispersal ability (Gillespie et al. 1994). These larger range buffers did not change the overall trend of the results, and only slightly changed the magnitude of the coefficient estimates and confidence intervals (Table S10).

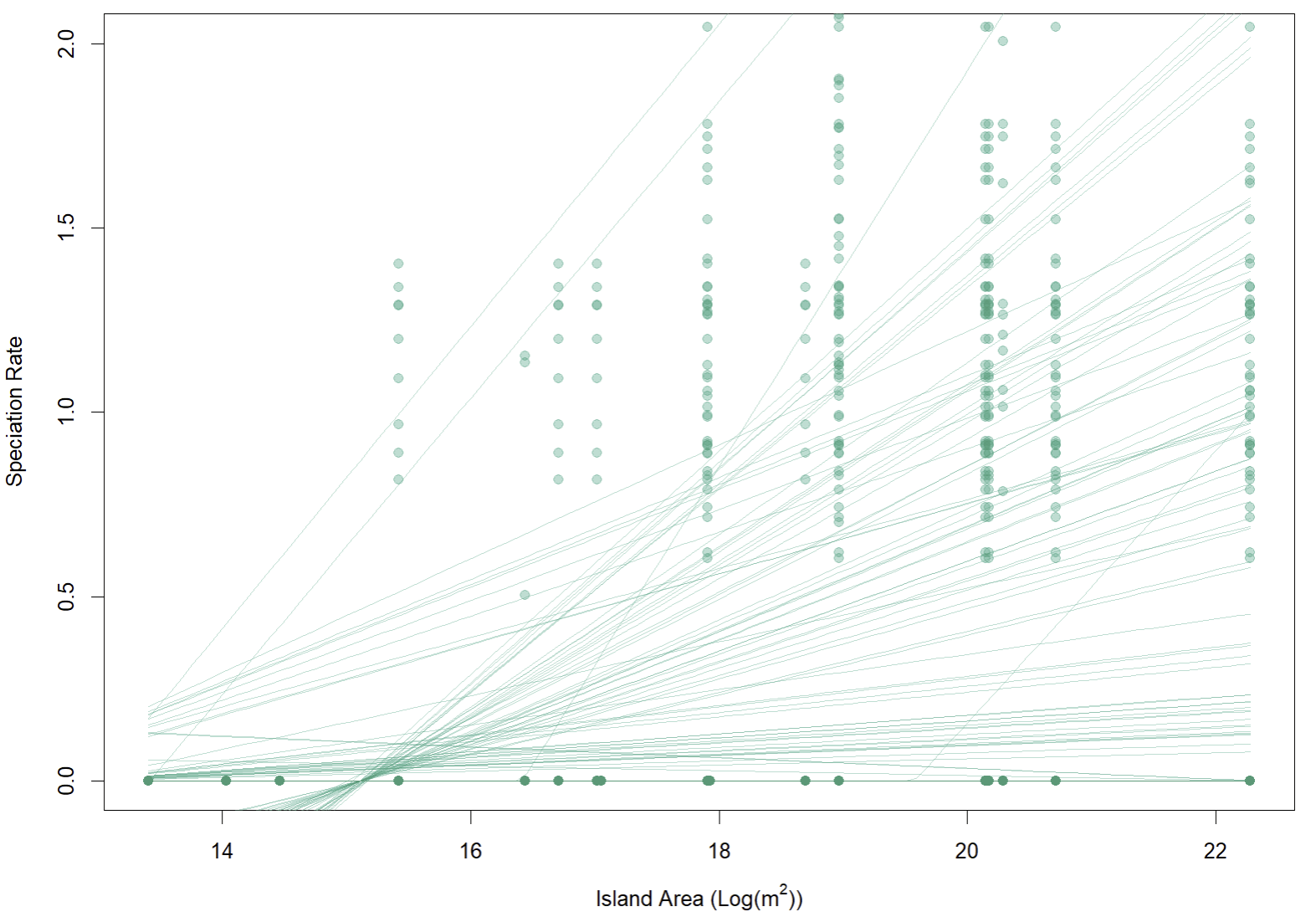

**Figure S1.** Speciation-area relationshops (SpARs) inferred for each tree in the “multiphylo” object obtained from Jetz et al. (2012). We show the full distribution to determine whether a dominant pattern would emerge.

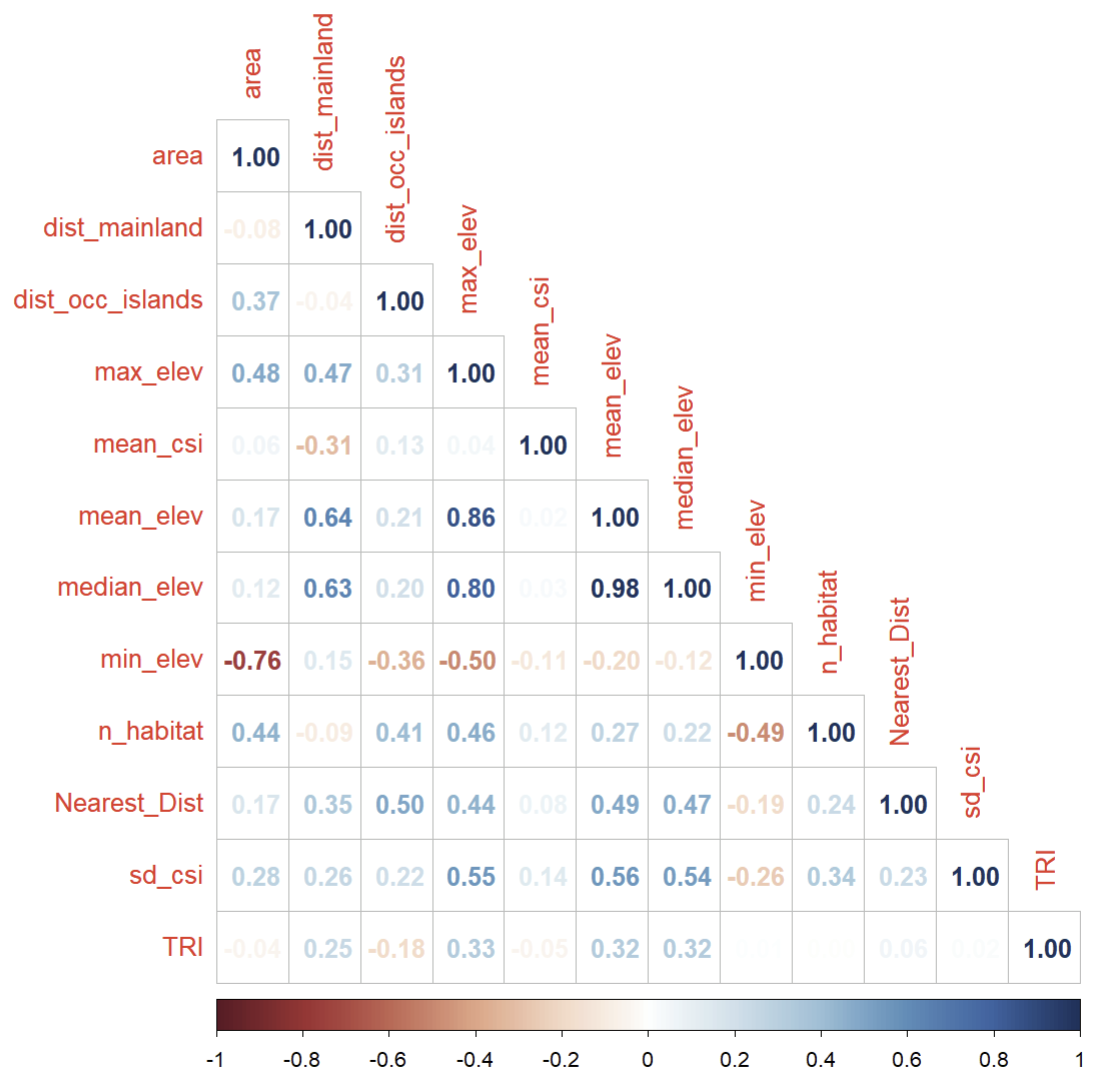

**Figure S2.** Pearson’s correlation (r) across all candidate predictor variables. Variables include: the area of an island (area), the nearest distance from an island to a continent (dist_mainland), the nearest distance from a given island to an island with an occurrence (dist_occ_islands), maximum elevation of an island (max_elev), mean of Climate Shift Index for an island (mean_csi), mean elevation of an island (mean_elev), median elevation of an island (median_elev), minimum elevation of an island (min_elev), number of unique habitats occupied by a given taxon on an island (n_habitat), distance from one island centroid to the closest island centroid (Nearest_Dist), standard deviation of Climate Stability Index for an island (sd_csi), and Terrain Ruggedness Index for an island (TRI).

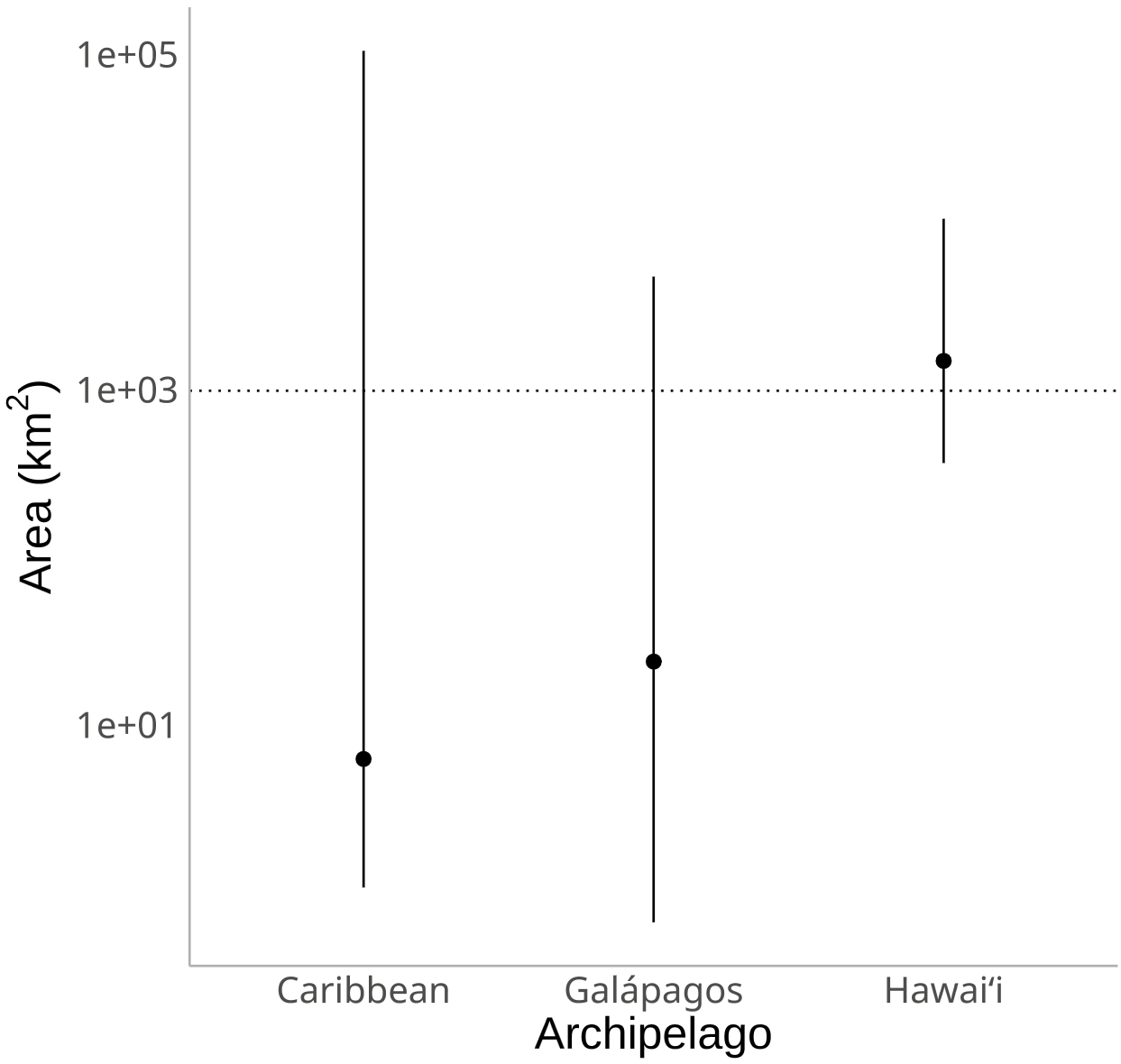

**Figure S3.** Range of island areas for each archipelago of interest. The point represents the mean island area (in km^2^) and the lines extend to the minimum and maximum island area. The dotted line at y = 986 km^2^ represents the minimum breakpoint value estimated in the species-area relationships described in the main text.

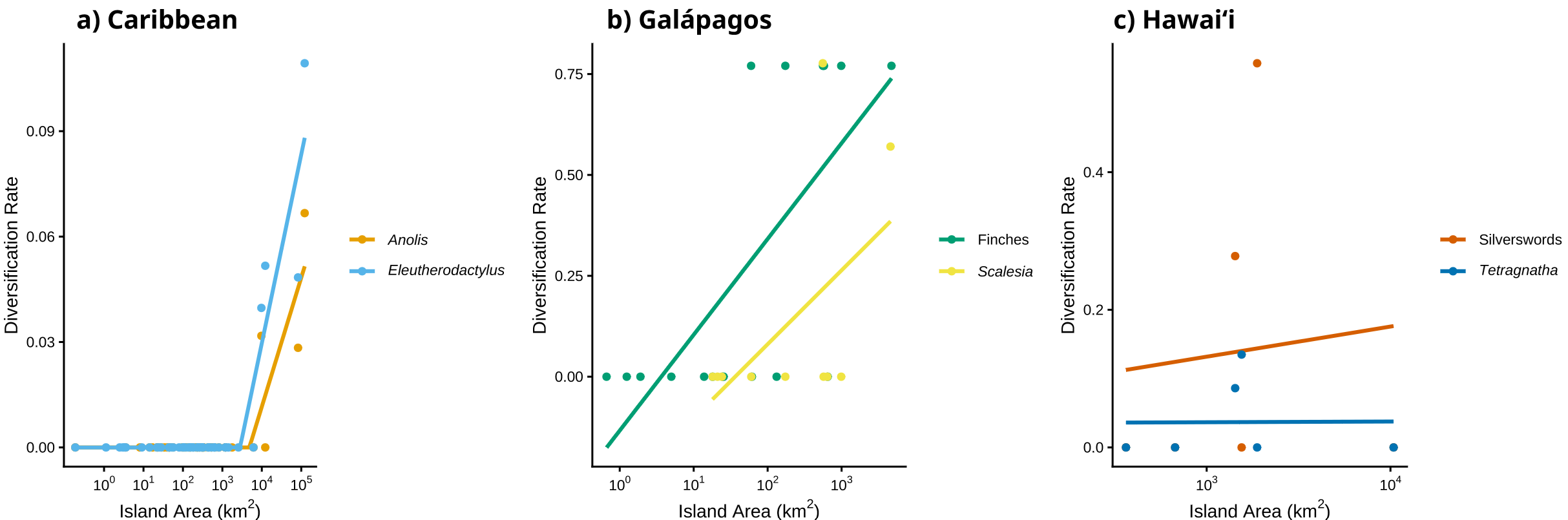

**Figure S4.** Speciation-area relationships (SpARs) for the six focal taxa. Analyses grouped by archipelago: Caribbean (a), Galápagos (b), and Hawaiian (c) Islands. Diversification rates presented on the y-axis are calculated with an extinction fraction (ε) of 0.5.

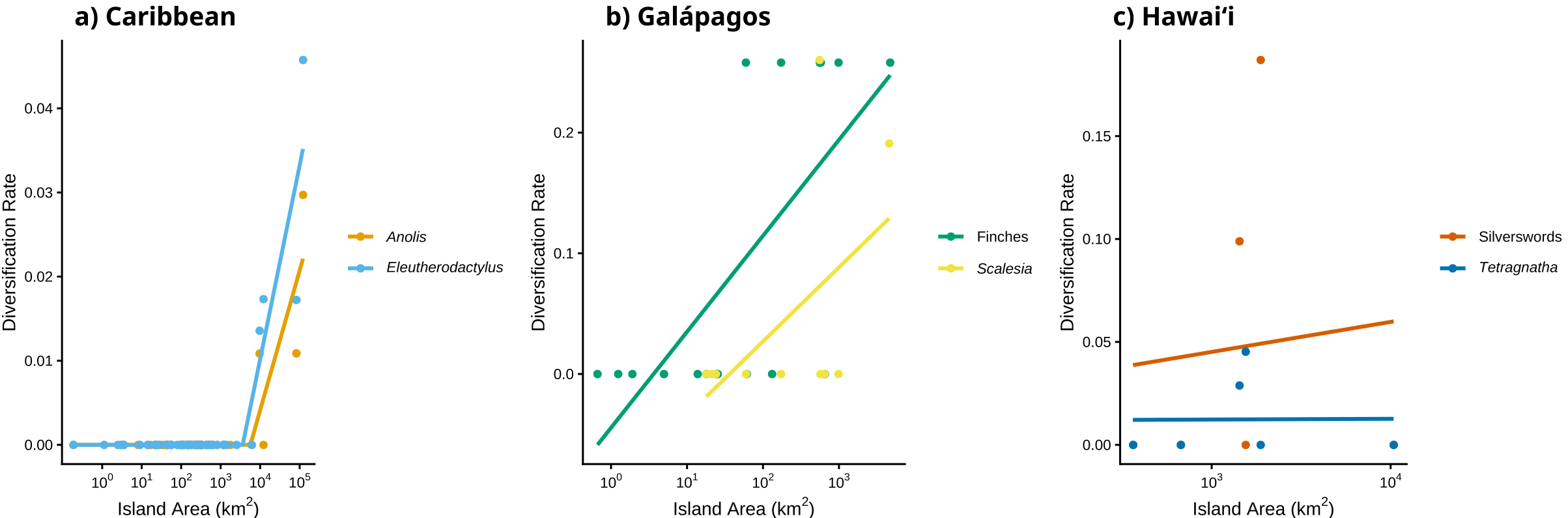

**Figure S5.** Speciation-area relationships (SpARs) for the six focal taxa. Analyses grouped by archipelago: Caribbean (a), Galápagos (b), and Hawaiian (c) Islands. Diversification rates presented on the y-axis are calculated with an extinction fraction (ε) of 0.9.

**Table S1.** Description of each phylogenetic tree used in speciation-area relationship analyses. There were 100 trees included in Jetz et al. (2012), so the tree depth value presented here is the average among these trees.

| Archipelago | Taxon | Reference | Number of tips | Tree depth (Ma) |
| --- | --- | --- | --- | --- |
| Caribbean | *Anolis* | Patton et al. (2021) | 315 | 51.5 |
|  | *Eleutherodactylus* | Portik et al. (2023) | 177 | 37.7 |
| Galápagos | Finches | Jetz et al. (2012) | 13 | 4.9 |
|  | *Scalesia* | Fernandez-Mazuecos et al. (2020) | 15 | 1.2 |
| Hawaiʻi | Silverswords | Landis et al. (2018) | 35 | 4 |
|  | *Tetragnatha* (Spiny Leg clade) | Kennedy et al. (2022) | 19 | 6 |

**Table S2.** Comparison between the number of available species ranges available from IUCN and the number of species included in richness data for each lineage. Based on the criteria described in Text S1, either IUCN ranges were used directly or ranges estimated by adding a 10 m buffer around GBIF occurrence records were used to estimate the number of habitats occupied by a lineage on each island.

| Lineage | Percentage of species in richness data also in IUCN data (IUCN/ richness) | Dataset used for species ranges |
| --- | --- | --- |
| *Eleutherodactylus* | 95.6% (151/158) | IUCN |
| *Anolis* | 84.5% (136/161) | IUCN |
| *Scalesia* | 6.67% (1/15) | GBIF |
| Galápagos finches | 30.8% (4/13) | IUCN |
| Hawaiian silverswords | 27.3% (18/66) | IUCN |
| *Tetragnatha* (Spiny Leg clade) | 0% (0/19) | GBIF |

**Table S3.** Model averaged coefficients for models with ΔAIC < 4 when presence is the response variable, but where distance to the closest island with an occurrence is not a predictor. Bolded rows correspond to variables that significantly contribute to the model.

| Predictor | Coefficient | Lower bound of 95% CI | Upper bound of 95% CI |
| --- | --- | --- | --- |
| Island area | 0.0484 | -0.589 | 0.686 |
| **Distance to mainland** | **1.156** | **0.636** | **1.677** |
| Maximum elevation | 0.089 | -0.269 | 0.448 |
| Mean of Climate Stability Index | 0.174 | -0.115 | 0.463 |
| **Number of habitats** | **0.282** | **0.228** | **0.335** |
| **Distance to closest other island** | **0.383** | **0.154** | **0.612** |
| Standard deviation of Climate Stability Index | 0.016 | -0.273 | 0.305 |

**Table S4.** Summary statistics for the uncorrelated island-level predictor variables used when constructing models.

| Archipelago | Predictor | Mean | Median | Standard deviation |
| --- | --- | --- | --- | --- |
| Caribbean | Island area (m^2^) | 4.6x10^8^ | 3.5x10^6^ | 5.7x10^9^ |
|  | Distance to mainland (m) | 4.3x10^5^ | 3.5x10^5^ | 2.3x10^5^ |
|  | Distance to nearest other island (m) | 1.4x10^4^ | 6311 | 2.3x10^4^ |
|  | Distance to nearest island with taxon presence (*Anolis*) (m) | 2.3x10^4^ | 6.6x10^4^ | 6.0x10^4^ |
|  | Distance to nearest island with taxon presence (*Eleutherodactylus*) (m) | 1.5x10^5^ | 1.2x10^5^ | 1.1x10^5^ |
|  | Maximum elevation (m) | 109 | 22 | 330 |
|  | Mean of CSI | 0.15 | 0.14 | 0.03 |
|  | Standard deviation of CSI | 5x10^-3^ | 2x10^-3^ | 8x10^-3^ |
|  | TRI | 13 | 5.4 | 19 |
|  | Number of habitats (*Anolis*) | 5.6 | 5 | 6.1 |
|  | Number of habitats (*Eleutherodactylus*) | 3.5 | 0 | 6.2 |
| Galápagos | Island area (m^2^) | 3.8x10^8^ | 2.5x10^7^ | 1.0x10^9^ |
|  | Distance to mainland (m) | 1.1x10^6^ | 1.1x10^6^ | 6.0x10^4^ |
|  | Distance to nearest other island (m) | 3.3x10^4^ | 3.4x10^4^ | 1.8x10^4^ |
|  | Distance to nearest island with taxon presence (Galápagos finches) (m) | 3.6x10^4^ | 3.9x10^4^ | 1.9x10^4^ |
|  | Distance to nearest island with taxon presence (*Scalesia*) (m) | 4.8x10^4^ | 4.1x10^4^ | 2.2x10^4^ |
|  | Maximum elevation (m) | 482 | 254 | 518 |
|  | Mean of CSI | 1.4x10^-1^ | 1.6x10^-1^ | 6.8x10^-2^ |
|  | Standard deviation of CSI | 7.6x10^-3^ | 6.7x10^-3^ | 7.1x10^-3^ |
|  | TRI | 35 | 22 | 29 |
|  | Number of habitats (Galápagos finches) | 7.4 | 6 | 7.8 |
|  | Number of habitats (*Scalesia*) | 4.7 | 2.5 | 5.6 |
| Hawaiʻi | Island area (m^2^) | 2.7x10^9^ | 1.5x10^9^ | 3.8x10^9^ |
|  | Distance to mainland (m) | 3.7x10^6^ | 3.7x10^6^ | 3.5x10^4^ |
|  | Distance to nearest other island (m) | 9.4x10^4^ | 8.4x10^4^ | 6.1x10^4^ |
|  | Distance to nearest island with taxon presence (silverswords) (m) | 9.4x10^4^ | 8.4x10^4^ | 6.1x10^4^ |
|  | Distance to nearest island with taxon presence (*Tetragnatha*) (m) | 9.4x10^4^ | 8.4x10^4^ | 6.1x10^4^ |
|  | Maximum elevation (m) | 2093 | 1540 | 1.3x10^3^ |
|  | Mean of CSI | 0.12 | 0.11 | 2.4x10^-2^ |
|  | Standard deviation of CSI | 1.6x10^-2^ | 1.1x10^-2^ | 1.8x10^-2^ |
|  | TRI | 40 | 43 | 13 |
|  | Number of habitats (silverswords) | 23 | 23.5 | 5.3 |
|  | Number of habitats (*Tetragnatha*) | 4.3 | 4 | 3.4 |

**Table S5.** Results for the power analyses aiming to determine whether our data lack the resolution to find breakpoints in both species-area relationships (SARs) and speciation-area relationships (SpARs) across the three archipelagos of interest generally, and across the six lineages of interest specifically.

| Archipelago or lineage | Number of islands | Minimum area (log(m^2^)) | Maximum area (log(m^2^)) | Breakpoint in range | Power (SAR parameters) | Power (SpAR parameters) |
| --- | --- | --- | --- | --- | --- | --- |
| Caribbean | 458 | 13.9 | 25.4 | True | 1 | 1 |
| Galápagos | 32 | 13.4 | 22.3 | True | 0.244 | 0.199 |
| Hawaiʻi | 11 | 19.7 | 23.1 | True | 0.352 | 0.542 |
| *Anolis* | 46 | 12.1 | 25.5 | True | 1 | 1 |
| *Eleutherodactylus* | 46 | 12.1 | 25.5 | True | 1 | 1 |
| Finches | 17 | 13.4 | 22.3 | True | 0.208 | 0.186 |
| *Scalesia* | 10 | 16.7 | 22.2 | True | 0.205 | 0.179 |
| *Tetragnatha* | 6 | 19.7 | 23.1 | True | 0.411 | 0.542 |
| Silverswords | 6 | 19.7 | 23.1 | True | 0.401 | 0.528 |

**Table S6.** Estimated breakpoints and their 95% confidence intervals (CIs) for speciation-area relationships (SpARs) of two focal taxa that have diversified through adaptive radiation on each archipelago of interest. Only Caribbean taxa have breakpoints in their SpARs, while focal taxa occurring in the Galápagos and Hawaiian Islands do not have breakpoints in their SpARs.

| Archipelago | Taxon | Breakpoint (log(m^2^)) | Lower Bound of CI (2.5%) | Upper Bound of CI (97.5%) |
| --- | --- | --- | --- | --- |
| Caribbean | *Anolis* | 22.3 (4839 km^2^) | 21.9 (3243 km^2^) | 22.5 (5910 km^2^) |
|  | *Eleutherodactylus* | 21.7 (2655 km^2^) | 21.0 (1319 km^2^) | 22.4 (5348 km^2^) |

**Table S7.** Model averaged coefficients for models with ΔAIC < 4 when richness is the response variable. Bolded rows correspond to variables that significantly contribute to the model.

| Predictor | Coefficient | Lower bound of 95% CI | Upper bound of 95% CI |
| --- | --- | --- | --- |
| **Island area** | **0.120** | **0.083** | **0.157** |
| Distance to mainland | 0.060 | -0.110 | 0.229 |
| **Distance to closest island with occurrence** | **0.22**5 | **0.063** | **0.38**7 |
| **Maximum elevation** | **0.083** | **0.002** | **0.163** |
| Mean of Climate Shift Index | -0.019 | -0.147 | 0.107 |
| **Number of habitats** | **0.041** | **0.022** | **0.060** |
| Distance to closest other island | -0.049 | -0.128 | 0.030 |
| Standard deviation of Climate Shift Index | 0.042 | -0.102 | 0.186 |
| Terrain Ruggedness Index | 0.076 | -0.043 | 0.196 |

**Table S8.** Model averaged coefficients for models with ΔAIC < 4 when presence is the response variable. Bolded rows correspond to variables that significantly contribute to the model.

| Predictor | Point estimate | Lower bound of CI (2.5%) | Upper bound of CI (97.5%) |
| --- | --- | --- | --- |
| Island area | 0.431 | -1.639 | 2.502 |
| **Distance to mainland** | **0.997** | **0.469** | **1.526** |
| **Distance to closest island with occurrence** | **-0.868** | **-1.343** | **-0.393** |
| Maximum elevation | 0.063 | -0.252 | 0.378 |
| Mean of Climate Shift Index | 0.231 | -0.064 | 0.526 |
| **Number of habitats** | **0.279** | **0.223** | **0.336** |
| **Distance to closest other island** | **0.573** | **0.303** | **0.844** |
| Standard deviation of Climate Shift Index | -0.004 | -0.301 | 0.292 |
| Terrain Ruggedness Index | 0.068 | -0.196 | 0.332 |

**Table S9.** Predictor variables that significantly contribute to models with ΔAIC < 4 when either richness or presence is the response variable, and when archipelago is treated as either a random effect or a fixed effect in the models. Predictors that are not significant are signified with “NS,” while significant predictors are designated with an asterisk (*).

|  | Response: richness | | Response: presence | |
| --- | --- | --- | --- | --- |
| Predictor | Archipelago as random effect | Archipelago as fixed effect | Archipelago as random effect | Archipelago as fixed effect |
| Distance to mainland | NS | NS | * | * |
| Distance to nearest island | NS | NS | * | * |
| Distance to nearest island with taxon presence | * | * | * | * |
| Island area | * | * | NS | NS |
| Maximum elevation | NS | NS | NS | NS |
| Mean CSI | NS | NS | NS | NS |
| Standard deviation of CSI | NS | NS | NS | NS |
| TRI | NS | NS | NS | NS |
| Number of habitats | * | * | * | * |

**Table S10.** Variable importance and coefficient point estimates for predictors in models that are run with habitat values adjusted according to dispersal ability as discussed in Text S1. Variable importance is calculated using the sum of model weights for models with ΔAIC < 4. Variables with an importance of 1 appear in all models with ΔAIC < 4. Variables showing no overlap with 0 in their 95% CI coefficient estimates based on model average estimates are marked with an asterisk.

|  | Importance | | Coefficient Point Estimate | |
| --- | --- | --- | --- | --- |
| Variable | Richness | Presence | Richness | Presence |
| Island Area | 1* | 0.28 | 0.127 | 0.415 |
| Distance to Island with Occurrence | 1* | 1* | 0.243 | -0.865 |
| Number of Habitats | 0.94* | 1* | 0.028 | 0.280 |
| Terrain Ruggedness Index | 0.35 | 0.27 | 0.079 | 0.085 |
| Distance to Mainland | 0.12 | 1* | 0.021 | 1.01 |
| Maximum Elevation | 0.82* | 0.22 | 0.102 | 0.049 |
| Distance to Nearest Island | 0.30 | 1* | -0.045 | 0.574 |
| Standard Deviation of Climate Stability Index | 0.18 | 0.21 | 0.041 | -0.001 |
| Mean of Climate Stability Index | 0.12 | 0.47 | -0.015 | 0.202 |

**Literature cited (excluding citations duplicated from main text)**

Gillespie, R. G., Croom, H. B., & Palumbi, S. R. (1994). Multiple origins of a spider radiation in Hawaii. *Proceedings of the National Academy of Sciences*, 91, 2290-2294.
